# Geometric Analysis Reveals Collagen Reticularity as a Prognostic Biomarker in Recurrent and/or Metastatic Head and Neck Squamous Cell Carcinoma

**DOI:** 10.64898/2026.12.11.773183

**Authors:** Emmanuel Bouilhol, Anne Sudaka, Faisal Jayousi, Marta Jimenez, Séverine Tabone-Eglinger, Ivan Bièche, Bastien Cabarrou, Thomas Filleron, Constance Lamy, Laure Monard, Fabienne Anjuère, Anne-Odile Hueber, Christophe Le Tourneau, Caroline Even, Laure Blanc-Féraud, Xavier Descombes, Ellen Van Obberghen-Schilling

## Abstract

Fibrillar collagens are major structural components of the tumor extracellular matrix, yet their spatial organization remains underexploited as a source of clinically relevant biomarkers. We developed ECMQuant, a computational framework combining stain separation, collagen segmentation, deep learning, and quantitative morphological analysis to characterize stromal collagen architecture from routine Hematoxylin, Eosin, Saffron (HES)-stained histological sections. ECMQuant was applied to 1,889 regions of interest from tumors of 188 immunotherapy-naive patients with recurrent and/or metastatic head and neck squamous cell carcinoma enrolled in the TopNivo trial (NCT03226756). We assessed both objective response (CR/PR versus SD/PD) and primary resistance (PD versus CR/PR/SD). Objective response was not associated with the composite collagen indices, whereas primary resistance was associated with higher directional order and lower reticularity (FDR-adjusted q = 0.0167 for both). Survival analyses showed that low-directional-order/high-reticularity tumors had the most favorable outcomes, whereas high-directional-order/low-reticularity tumors had the poorest survival. In a multivariable Cox model including all 188 patients and adjusting for biopsy site and biopsy type, the unfavorable phenotype was associated with shorter overall survival (HR = 2.67, 95% CI 1.51–4.72; P = 7.4 × 10⁻⁴). These findings identify collagen architecture as a prognostic marker and as a tissue feature associated with primary resistance to anti-PD-1 therapy in advanced HNSCC.

## Introduction

Understanding how tumors develop treatment resistance and predicting which patients will benefit from therapy remain major challenges in oncology. This issue is particularly important in head and neck squamous cell carcinoma (HNSCC), the predominant histological subtype of head and neck cancer, which is associated with poor survival rates due to late diagnosis and frequent locoregional recurrence ^1^. Although immune checkpoint inhibitors have considerably improved outcomes in HNSCC, response rates remain limited. In patients refractory to platinum-based therapy, objective response rates to immunotherapy are as low as 13.3% ^2,3^. These data highlight a critical need for robust biomarkers of therapeutic resistance and innovative tools to refine patient stratification.

HNSCC is characterized by a profoundly immunosuppressive tumor microenvironment. Single-cell and spatial profiling studies have revealed marked heterogeneity in immune infiltration ranging from inflamed phenotypes to immune-excluded states ^4^. Concomitantly, HNSCC frequently displays a dense desmoplastic stroma enriched in cancer-associated fibroblasts (CAFs) ^5^, the principal producers of the tumor extracellular matrix (ECM) ^6^. Beyond serving as a molecular scaffold, the ECM actively regulates tumor progression and immune control ^7–10^. Through biochemical and mechanical signaling, it shapes cellular behavior across scales.

Fibrillar collagens ^11^ form the main structural framework of the tumor ECM. Pathological remodeling leads to marked changes in fiber density, bundling, alignment, and orientation, characteristics that are linked to disease progression across various cancer types ^12–14^. These architectural changes influence tumor biology and tumor immunology through both molecular and biophysical mechanisms. Collagen binding to its receptors, including integrins and discoidin domain receptors, on tumor cells can promote escape from dormancy, metastatic spread and therapy resistance in head and neck cancer ^15,16^. Collagen also plays a crucial role in immune cells by suppressing anti-tumor responses ^17^ ^18^. Collagen binding to inhibitory receptors such as LAIR1 contributes directly to CD8⁺ T-cell dysfunction and resistance to immunotherapy ^19^. Increased matrix density and alignment further modify tissue stiffness and mechanotransduction, but also interstitial diffusion and immune cell trafficking ^20,21^. Thus, dense or highly organized collagen networks may therefore generate immune-excluded tumor states not solely through molecular signaling, but through spatial structuring of the tumor microenvironment. Conversely, collagen degradation and fragment release can also actively regulate immune cell behavior, as collagen uptake and collagen-derived peptides influence immune cell differentiation and polarization, contributing to immunosuppressive tumor states^22,23^.

Collectively, these observations suggest that collagen architecture constitutes a structurally encoded layer of biological information integrating fibroblast activation, immune regulation, and therapeutic resistance. Yet, stromal evaluation in routine pathology remains largely qualitative. Conventional histological captures stromal fibrosis but does not resolve higher-order collagen features such as anisotropy, structural heterogeneity, network topology, or tumor-stroma spatial relationships, metrics that typically require special stains, polarization-based microscopy or second harmonic generation imaging ^24,25^. Although recent computational frameworks such as the collagen disorder architecture (CoDA) model ^26^ and machine learning-based image synthesis approaches ^27^ extract collagen-related features from routine Hematoxylin and Eosin (HE) slides, they do not explicitly isolate fibrillar collagen as a distinct structural compartment.

HES staining provides a clinically scalable solution. By selectively staining fibrillar collagens in a distinct peach-orange hue, saffron enhances contrast between stroma and epithelium without requiring additional dedicated connective tissue stains or advanced imaging modalities. This spectral distinction enables extraction of quantitative descriptors of collagen, including area fraction, local density gradients, orientation dispersion, alignment entropy, bundle thickness, fractal complexity, and network connectivity. These metrics capture both compositional and geometric properties of the collagen ECM and allow its representation as a measurable spatial system.

Here, we hypothesized that collagen architecture revealed by HES staining contains clinically relevant information associated with survival and primary resistance to immunotherapy in HNSCC. We therefore developed a collagen-focused computational image analysis framework to investigate ECM organization in HES-stained whole-slide images from patients with recurrent and/or metastatic disease enrolled in a multicentric immunotherapy trial with PD-1 blockade. Collagen descriptors were quantified along three biologically relevant axes: directional order (fiber alignment and straightness), reticularity (collagen branching and network connectivity), and abundance (matrix quantity and distribution). By integrating architectural metrics with clinical outcomes, we sought to determine whether structurally encoded ECM signatures define distinct prognostic and treatment-associated phenotypes.

## Results

### Analysis of the desmoplastic stroma in HES-stained samples of recurrent/metastatic HNSCC

With the aim of developing clinically relevant collagen descriptors associated with survival and resistance to immunotherapy in HNSCC, we obtained unstained sections of formalin-fixed paraffin-embedded (FFPE) tumors from 188 immunotherapy-naive patients enrolled in the TopNivo clinical trial, a French multicentric study of nivolumab (anti-PD-1) in patients with recurrent and/or metastatic platinum-refractory HNSCC (NCT03226756). Among the 179 patients with an evaluable best response, 8 achieved complete response (CR), 27 partial response (PR), 35 stable disease (SD), and 109 progressive disease (PD); best response was unavailable for 9 patients. The p16 status was available for 116 patients. Patient and tumor sample characteristics are presented in **Table 1**. As shown in **Figure 1a**, slides were stained with HES according to routine pathology practice and digitized for quality control and histological examination by a specialized otorhinolaryngology pathologist. Regions of interest (ROIs) encompassing tumor epithelial cells and stromal tissue were annotated on the whole-slide images (WSIs) for computational analyses.

**Figure 1.**
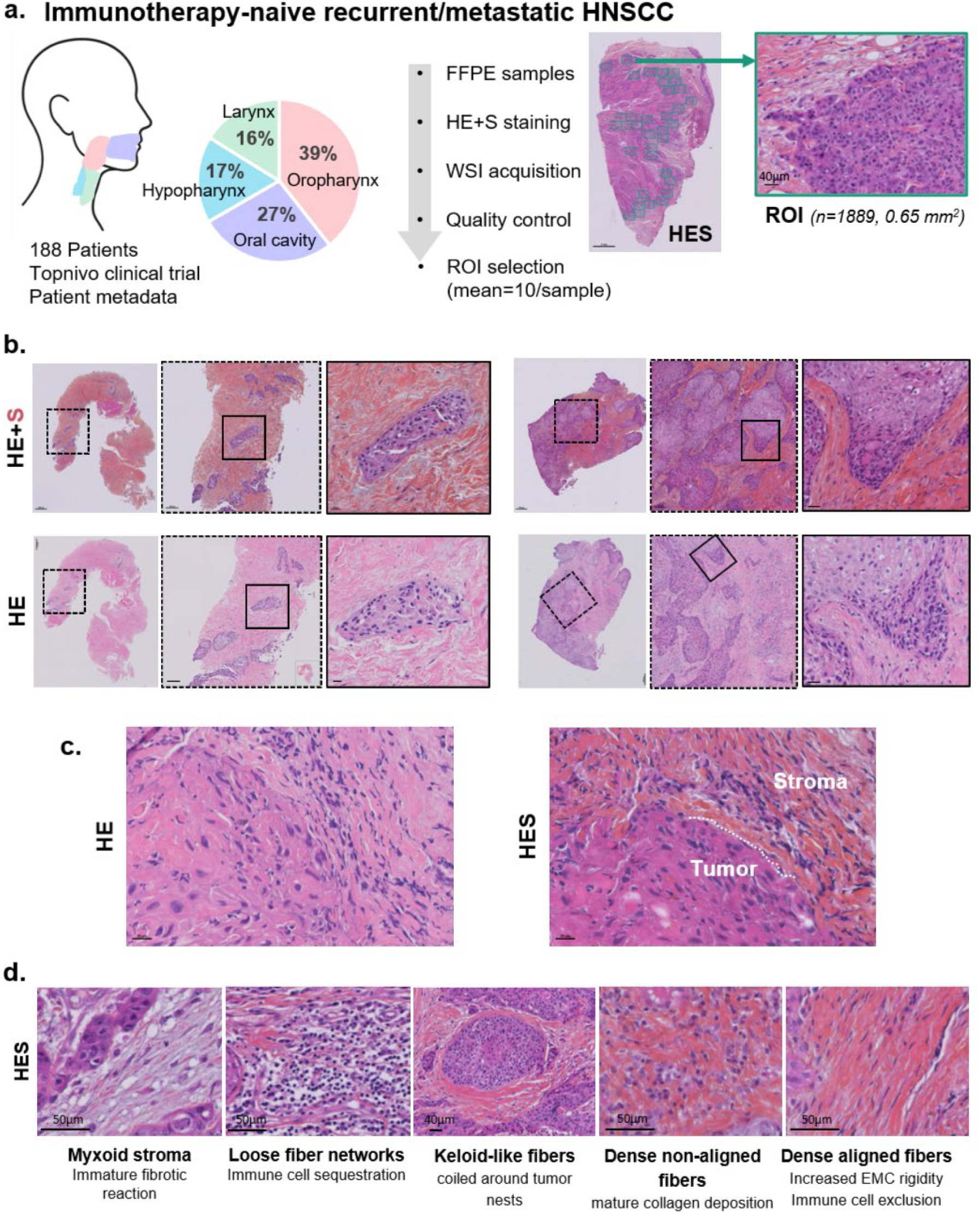
Clinical context and collagen detection R/M HNSCC. a. Patient cohort and workflow for collagen analysis in FFPE samples from 188 patients enrolled in the TopNivo immunotherapy trial. b. Representative nested images of an HNSCC from the Check’Up clinical trial (NCT03412058) stained with HES (top) or HE (bottom), illustrating enhanced visualization of stromal collagen with saffron. This illustrative sample is not part of the 188-patient TopNivo quantitative cohort. Boxed areas denote regions shown at higher magnification. c. Tumor–stroma interface (dotted line) in sequential slides of a tumor stained with HE or HES, as indicated. d. Examples of heterogeneous stromal features in HNSCC tissue.

**Table 1.** Clinical variables and characteristics of tumor samples (n=188)

| **Tumor type and sample characteristics<br>number of patients (%)** |  | **Patient characteristics<br>number of patients (%)** |  | **Prior treatments and response to anti-PD1<br>number of patients (%)** |  |
|---|---|---|---|---|---|
| **Disease type** |  | **Sex** |  | **Systemic treatments** |  |
| Locoregional recurrence | 75 (39.9) | Female | 46 (24.5) | no systemic therapy | 18 (9.6) |
| Metastatic disease | 48 (25.5) | Male | 142 (75.5) | 1 systemic therapy | 95 (50.5) |
| Both | 65 (34.6) | **Age** |  | 2 or more systemic therapies | 75 (39.9) |
| **p16 status** |  | Median (range) | 63.0 (32.0, 87.0) |  |  |
| p16 positive | 23 (19.8) |  |  | **Radiotherapy (RT)** |  |
| p16 negative | 93 (80.2) | <70 yrs | 146 (77.7) | No prior RT | 18 (9.6) |
| Missing | 72 | >= 70 yrs | 42 (22.3) | RT | 170 (90.4) |
| **Primary site of cancer** |  | **ECOG performance score** |  | **Best Response** |  |
| Oropharynx | 74 (39.4) | 0 | 43 (22.9) | CR | 8 (4.5) |
| Oral cavity | 51 (27.1) | 1 | 117 (62.2) | PR | 27 (15.1) |
| Hypopharynx | 32 (17.0) | 2 | 28 (14.9) | SD | 35 (19.6) |
| Larynx | 30 (16.0) | **Tobacco status** |  | PD | 109 (60.9) |
| Other | 1 (0.5) | No smoking history | 33 (17.6) | Missing | 9 |
| **Biopsy site** |  | Former consumer | 111 (59.0) |  |  |
| Primary tumor | 160 (85.1) | Current consumer | 44 (23.4) |  |  |
| Metastatic site | 28 (14.9) | **Alcohol status** |  |  |  |
| **Biopsy type** |  | Non consumer | 71 (37.8) |  |  |
| New biopsy | 86 (45.7) | Former consumer | 67 (35.6) |  |  |
| Archived tumor | 102 (54.3) | Current consumer | 50 (26.6) |  |  |

Abbreviations: ECOG, Eastern Cooperative Oncology Group; CR, complete response; PR, partial response; SD, stable disease; PD, progressive disease.

While HE staining remains the most commonly used stain combination worldwide, HES staining is routinely used in several European diagnostic pathology laboratories. Saffron stains fibrillar collagens, predominantly type I and III, providing a peachy-orange color that enhances collagen visualization. The addition of saffron to standard HE improves contrast between stromal collagen and eosinophilic cytoplasmic elements, as can be seen by comparing images in **Figure 1b** top and bottom rows, thereby facilitating evaluation of fibrosis, desmoplasia, and detection of the tumor-stroma interface (**Figure 1c**), without requiring additional histological stains.

The tumor extracellular matrix (ECM) is a complex, dynamic, and heterogeneous entity. Much of our understanding of matrix deposition, maturation, and degradation derives from wound-healing studies ^28^, as cancer is often described as a wound that does not heal. During early wound healing, a provisional matrix forms in which fibroblast-derived fibronectin serves as a scaffold for fibrillar collagen deposition ^29^. As tissue maturation progresses, fibronectin is gradually degraded and replaced by collagen, resulting in an abundant but dysfunctional ECM that becomes progressively stiffened and linearized through the activity of crosslinking enzymes. The panels in **Figure 1c** illustrate, from left to right, examples of collagen evolution observed in the tumor ROIs, including an immature purplish myxoid stroma rich in glycosaminoglycans and without collagen, loose collagen fiber networks characteristic of an intermediate desmoplastic reaction, keloid-like fibers surrounding tumor islands and dense hypocellular collagen bundles, reticular or aligned, reminiscent of scar tissue.

### Neural Network performance in Best Response Classification

Prior to any handcrafted feature extraction or ECMQuant-based analysis (see below), we evaluated whether raw histological appearance alone contained sufficient predictive signal to discriminate treatment response. To this end, a convolutional neural network baseline was trained directly on HES ROIs, without any prior collagen-specific processing.

We used a ResNet-18 architecture initialized with ImageNet weights and fine-tuned for binary classification of best response, defined as complete response or partial response (CR/PR) versus stable disease or progressive disease (SD/PD), according to the Response Evaluation Criteria in Solid Tumors (RECIST), version 1.1. ROIs were randomly split at the patient level into training (80%), validation (10%), and test (10%) sets to avoid information leakage across subsets. The network was trained for 100 epochs with a batch size of 16. Given the imbalance between response groups (SD/PD, n= 134, being more prevalent than CR/PR, n=35), class weights were computed from training set frequencies and incorporated into the cross-entropy loss function to mitigate bias toward the majority class. To improve robustness and reduce overfitting, extensive data augmentation was applied during training using the Albumentations library. These augmentations were designed to account for variability in staining intensity, color balance, and local morphological heterogeneity while preserving structural information. This deep learning baseline provided a reference performance level based solely on global histomorphological patterns, against which the added value of collagen-specific quantitative descriptors derived from ECMQuant could be formally assessed.

The ResNet18 baseline demonstrated limited discriminative performance between CR/PR and SD/PD groups at the ROI level (**Table 2**). The model achieved a recall of 0.73 for CR/PR cases, but precision remained low (0.32), indicating a high false-positive rate. Conversely, the SD/PD class exhibited a recall of only 0.19. **Table 2** reports the corresponding class-specific precision, recall and F1-scores together with the ROI-level contingency table.

**Table 2.** RESNET18 neural network performance in Best Response classsification.

| **Class** | **Precision** | **Recall** | **F1-score** |
|---|---|---|---|
| **CR/PR** | 0.32 | 0.73 | 0.44 |
| **SD/PD** | 0.57 | 0.19 | 0.29 |
| **Overall accuracy** |  | 0.38 |  |
| **Contingency table (ROI-level predictions)** |  |  |  |
| **Ground truth \ Predicted** | **CR/PR** | **SD/PD** |  |
| **CR/PR** | 2875 | 1080 |  |
| **SD/PD** | 6090 | 1435 |  |

Abbreviations: CR, complete response; PR, partial response; SD, stable disease; PD, progressive disease.
Note: performance metrics and contingency counts are computed on ROI-level predictions; data splitting was performed at the patient level.

Overall, the classifier showed a strong prediction bias and failed to achieve balanced performance across response categories, despite class weighting and extensive data augmentation. These results suggest that global histomorphological information alone is insufficient to robustly capture treatment response associated tissue patterns. This observation motivated the development of the ECMQuant interpretable image analysis tool, designed to explicitly quantify collagen architectural properties rather than relying on implicit feature learning from raw HES inputs.

### Automated saffron stain separation and generation of binary collagen masks

The first step towards the characterization of collagen in our HES-stained tumor images was saffron stain separation. This was performed using a color deconvolution approach implemented in Python and integrated into an interactive Napari-based interface, as detailed in Methods. The user-guided optical density–based separation enabled reconstruction of saffron-only images for a subset of representative ROIs. A total of 22 manually deconvolved ROIs, belonging to 22 different WSI were used to generate the training dataset. These ROIs were divided into overlapping image patches, yielding 10,431 paired RGB-saffron samples for supervised learning.

To extend saffron extraction to the full cohort in a standardized manner, a customized attention U-Net detailed in Methods and schematized in **Figure 2**, was trained to reproduce the deconvolution-derived saffron signal directly from RGB HES images. The network takes RGB patches extracted from regions of interest as input and outputs a pixel-wise probability map corresponding to the saffron component.

**Figure 2.**
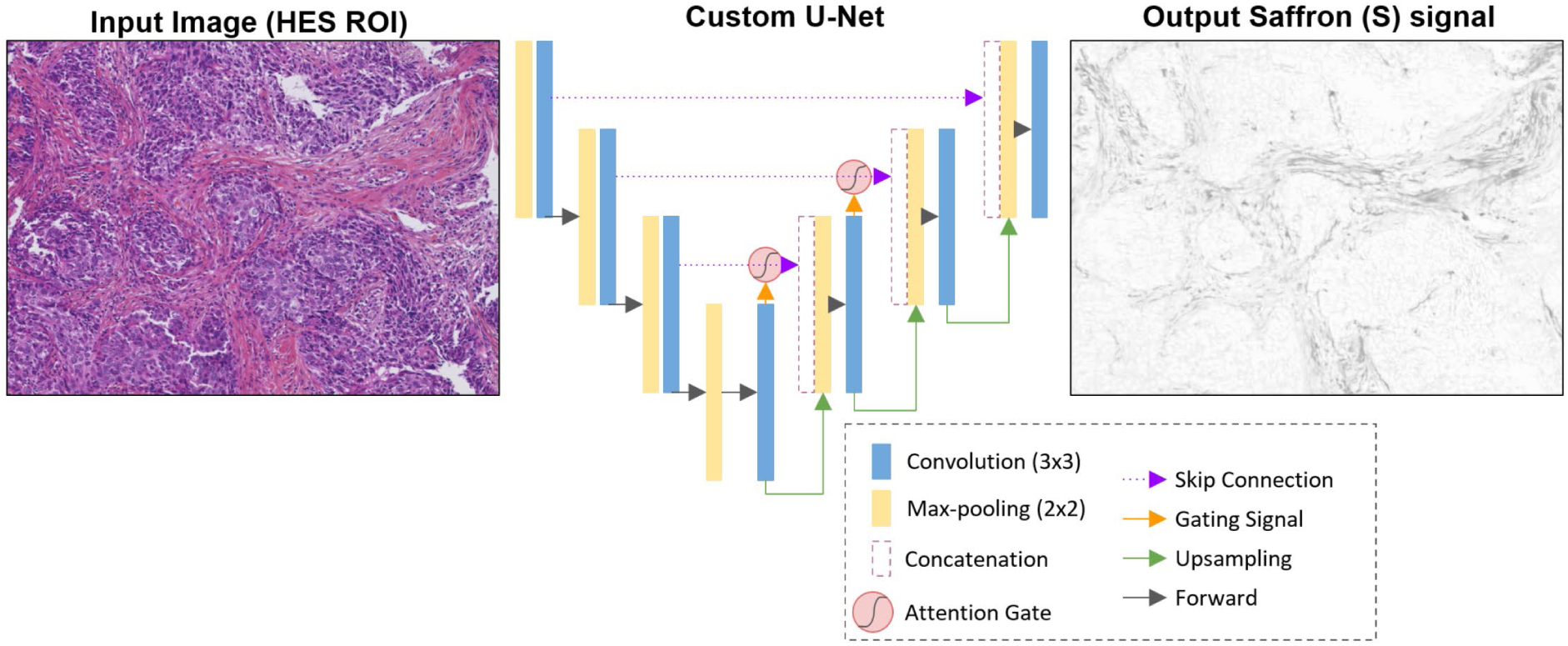
Stain separation pipeline for extraction of saffron signal enabling quantitative analysis of collagen in ROIs of HES-stained HNSCC. (left) HES-stained ROI input image, (middle) **Custom U-net**, (right) output saffron image.

Training converged steadily, and the predicted saffron maps showed close agreement with the manually deconvolved references (Dice coefficient = [0.95] on validation ROIs). Probability maps were converted into binary collagen masks using a fixed threshold (see Methods). The resulting masks provided coherent representations of collagen distribution across all ROIs and served as input for downstream feature extraction.

### Collagen feature selection

To comprehensively characterize collagen architecture, a fiber-based feature extraction strategy, termed ECMQuant, was applied to binary masks derived from the saffron channel (**Figure 3**). This approach focused on the explicit reconstruction and quantitative analysis of the collagen fiber network structure. Prior to skeletonization, binary collagen masks were morphologically processed to remove noise, small isolated objects, and spurious connections. The cleaned masks were subsequently skeletonized, allowing the collagen network to be represented as a one-pixel-wide structure while preserving its topology. This representation enabled the extraction of 19 graph-based morphometric descriptors capturing the abundance, organization and connectivity of collagen fibers.

**Figure 3.**
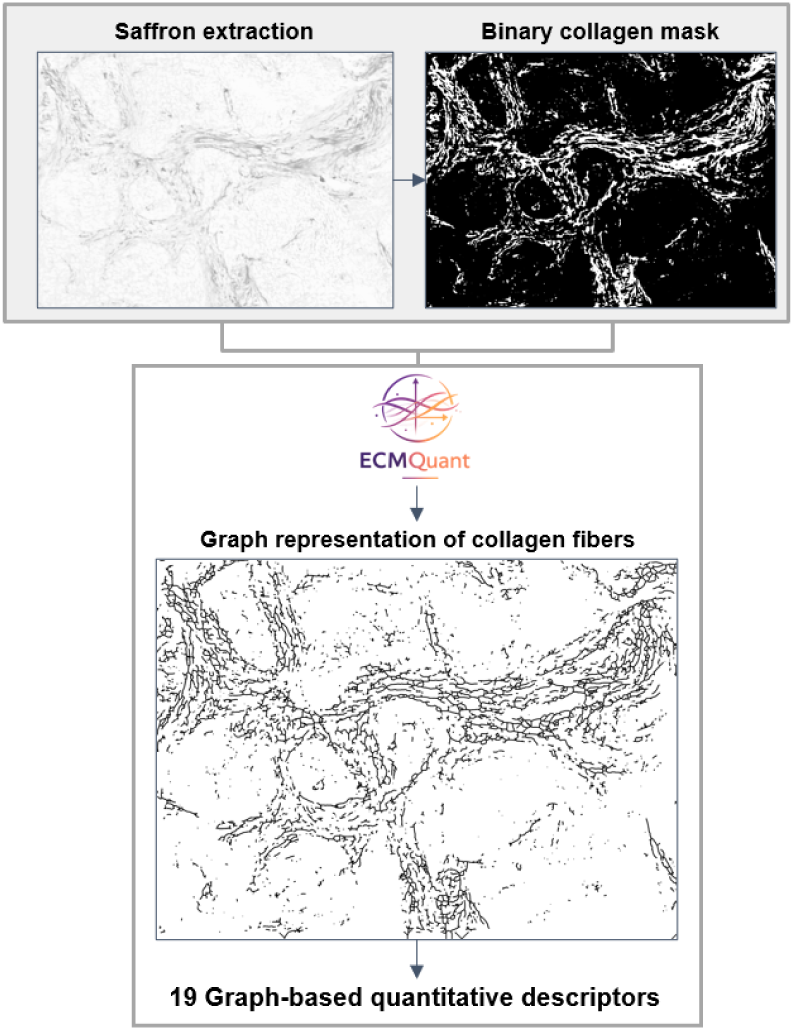
Graph-based quantification of collagen fiber features. Saffron signal output and derived binary mask enabling graph-based quantification of collagen fiber features in the ECMQuant pipeline.

### Collagen phenotypic feature classes

To provide a structured and biologically interpretable description of collagen organization, ECMQuant-derived features were grouped into three complementary classes: abundance, directional order, and reticularity (**Figure 4a** and defined in **Methods**).

**Figure 4.**
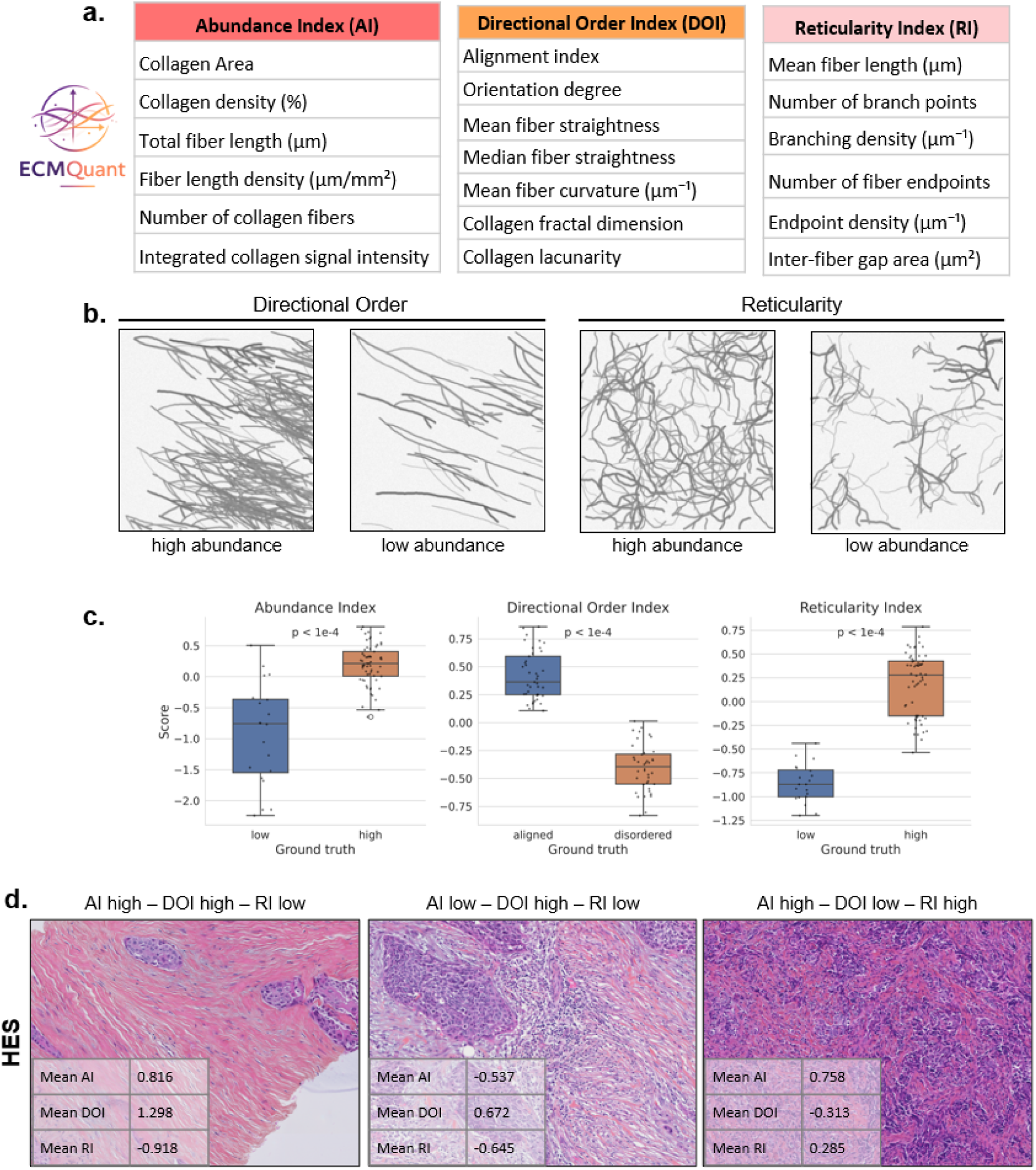
Multigroup classification of collagen organizational features using fiber analysis tools. a. Collagen features were grouped into three classes, as indicated. b. Synthetic images were generated to validate composite collagen feature scores. c. Quantification of ground truth collagen feature metrics derived from synthetic images. d. Representative HES-stained tumors showing mean AI, DOI, and RI scores.

*Collagen Abundance Index* (**AI**) describes the overall amount of fibrillar material within the region of interest and includes area-based, length-based, and intensity-based measurements (e.g., collagen area, collagen density, total fiber length, fiber density, number of fibers, and high-density material fraction). These metrics quantify how much collagen is present, independently of its spatial arrangement.

*Collagen Directional Order Index* (**DOI**) captures the geometric coherence and spatial anisotropy of the collagen network. This family includes descriptors of alignment, orientation dispersion, fiber straightness, curvature, fractal dimension, and lacunarity. Together, these features characterize the extent to which collagen fibers exhibit aligned, linear, and spatially coherent organization versus disordered configurations.

*Collagen Reticularity Index* (**RI**) reflects the topological structure of the collagen network. It includes mean fiber length, the number of endpoints and branchpoints, their normalized densities, and inter-fiber gap area. These features quantify how fibers are interconnected, branched, or fragmented, independently of their individual shape.

Together, this analysis framework enables a multiscale description of collagen phenotypes into quantitative load, directional organization, and network topology, thereby facilitating biologically meaningful comparisons across samples.

### Validation of composite collagen scores on simulated images

For validation of the composite collagen scores, synthetic collagen masks were generated using a custom stochastic fiber-network simulator (code available in the ECMQuant GitHub repository; see Code availability). Collagen abundance was controlled by varying fiber density, directional order by varying the concentration parameter of a von Mises distribution used to sample fiber orientations, and reticularity by modifying branching and merging parameters. The generated fiber skeletons were converted into binary masks of defined fiber thickness using a distance-transform-based procedure and were subsequently processed using the ECMQuant pipeline (**Figure 4b**). Raw morphometric features were extracted and grouped into three predefined classes corresponding to abundance, directional order and reticularity. Within each class, features were standardized using z-score normalization. For organization features expected to decrease with increasing alignment (e.g., orientation dispersion, curvature, lacunarity), the sign was inverted to preserve theoretical directionality. Composite scores were computed as the mean of standardized features within each class.

To assess the sensitivity of the composite scores to controlled structural variations, synthetic collagen masks were generated under low and high conditions for each structural axis. For collagen abundance, the low and high conditions corresponded to lower and higher simulated fiber densities, respectively. For directional order, they corresponded to broader and narrower fiber-orientation distributions, and for reticularity, to lower and higher probabilities of fiber branching and merging. Only the parameter associated with the structural axis being evaluated was varied, while the remaining simulation parameters were held constant.

For each structural axis, the distribution of the corresponding composite score was compared between the low and high conditions using a two-sided Mann–Whitney U test. This analysis tested whether ECMQuant assigned systematically different score values to images generated with contrasting levels of the targeted structural property. Each score significantly distinguished the corresponding low and high synthetic conditions (p < 1 × 10⁻⁴ for all comparisons), indicating that the scoring framework was sensitive to controlled changes in collagen abundance, directional order, and reticularity.

Partial correlations were observed between conditions, reflecting intrinsic structural dependencies in fibrillar networks (e.g. increased fiber density naturally promotes branching). Nevertheless, each composite score retained strong specific discriminative power.

To determine whether the composite indices responded as expected to controlled variations in collagen architecture, each index was evaluated under two contrasting synthetic conditions (Figure 4c): low versus high collagen abundance, aligned versus disordered fiber organization, and low versus high network reticularity. Composite indices were calculated from z-standardized features whose signs were defined a priori so that higher values represented greater abundance, stronger directional order, or greater reticularity. The Abundance Index was higher in the high-abundance condition, the Directional Order Index was higher in aligned than in disordered networks, and the Reticularity Index was higher in the high-reticularity condition. All three differences were statistically significant (two-sided Mann–Whitney U tests, p < 1 × 10⁻⁴ for all comparisons), showing that the indices were sensitive to controlled changes in their corresponding structural properties. ROIs of HES-stained sections from three different tumors and their corresponding composite collagen architecture scores are presented in **Figure 4d**.

### Association of collagen fiber features with clinical variables

Next, we evaluated univariable associations between patient-level collagen features and clinical variables (**Figure 5a**). Feature values obtained from multiple images were aggregated at the patient level using the median. Depending on the type of clinical variable, associations were quantified using Spearman’s rank correlation for continuous or ordinal variables, rank-biserial correlation derived from Mann–Whitney U tests for binary variables, and η² derived from Kruskal–Wallis tests for categorical variables with more than two levels. Statistical significance was assessed after correction for multiple testing. Overall, most associations were small according to their respective effect-size measures, and few remained significant after correction. p16 status, sex, age, ECOG performance status, alcohol consumption, systemic therapy, and prior radiotherapy showed no significant associations with individual collagen features. Disease extent and primary tumor site showed modest associations with a limited number of features. In site-specific analyses, oral cavity tumors were associated with greater collagen fiber straightness and reduced branching (**Figure 5b**).

**Figure 5.**
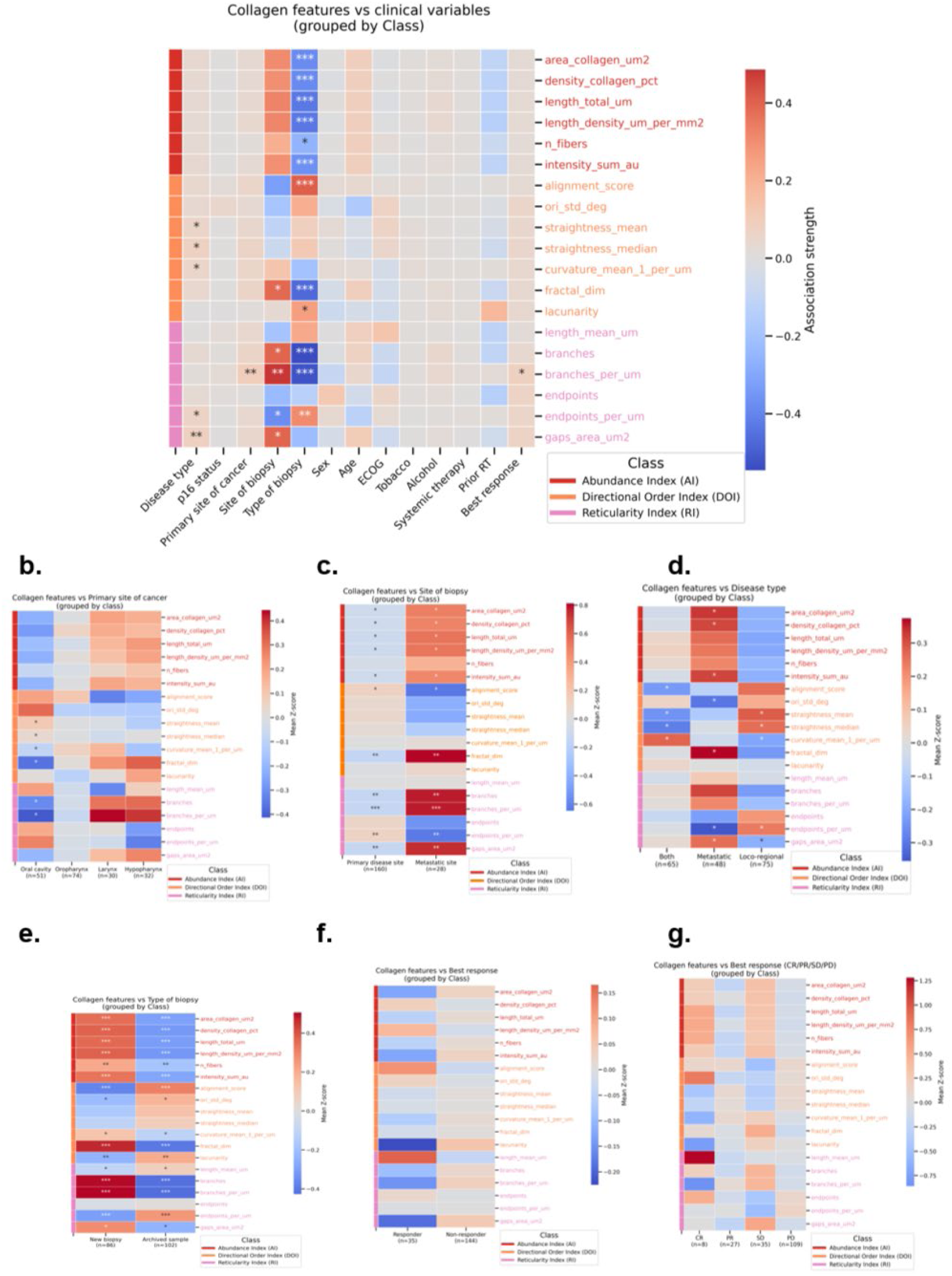
Analysis of individual collagen fiber features across clinical variables in patients from the TopNivo study. a. Heatmap of ECMQuant collagen fiber descriptors showing the strength (color scale) and statistical significance of associations (*p < 0.05; **p < 0.01; ***p < 0.001). b. Association of collagen fiber features with primary cancer site. c. Association with biopsy site. d. Association with disease type. e. Association with biopsy type (new versus archived). f. Association of individual collagen features with objective response (CR/PR versus SD/PD). g. Individual collagen features across the four RECIST best-response categories (CR, PR, SD and PD).

In contrast, two variables displayed a higher density of significant associations across features. The type of biopsy (new or archived) demonstrated multiple significant correlations affecting a broad range of collagen descriptors, including features capturing collagen abundance, directional order, and reticularity-related metrics. Several of these associations remained statistically significant after false discovery rate (FDR) correction using the Benjamini–Hochberg procedure. Similarly, the site of biopsy (primary disease or metastatic site) was associated with multiple collagen features, although the magnitude and number of significant associations were lower compared to the type of biopsy.

A closer look at the tumor-related variables revealed marked structural differences according to biopsy site. Metastatic lesions were characterized by features denoting increased collagen abundance and reticularity, whereas primary tumors exhibited relatively higher directional organization (Figure 5c). A similar gradient was observed across disease types, with metastatic disease displaying the highest abundance and connectivity metrics, loco-regional disease showing stronger alignment, and mixed cases occupying an intermediate architectural state (**Figure 5d**). Newly acquired biopsies exhibited increased collagen abundance and reticularity compared with archived tumor samples, while archived specimens showed relatively higher directional alignment (**Figure 5e**). Associations between individual collagen features and objective response (CR/PR versus SD/PD), and across the four RECIST best-response categories, are shown in **Figure 5f,g**. Analyses of the patient-level composite indices and primary resistance are presented below.

### Collagen architectural features stratify patient survival

We next analyzed whether the composite collagen indices (abundance, directional order and reticularity) could stratify patient survival. Given their continuous distribution across the cohort (**Figure 6a**), patients were stratified using a percentile-based approach. The lower (≤Q25) and upper (≥Q75) quartiles defined low and high groups, respectively, while intermediate cases were excluded from these individual-index comparisons to enhance group separation. Kaplan–Meier curves were used to depict overall survival (OS) and progression-free survival (PFS), and differences between groups were assessed using two-sided log-rank tests. Collagen abundance was not significantly associated with survival (OS p = 0.14; PFS p = 0.45; **Figure 6b**).

**Figure 6.**
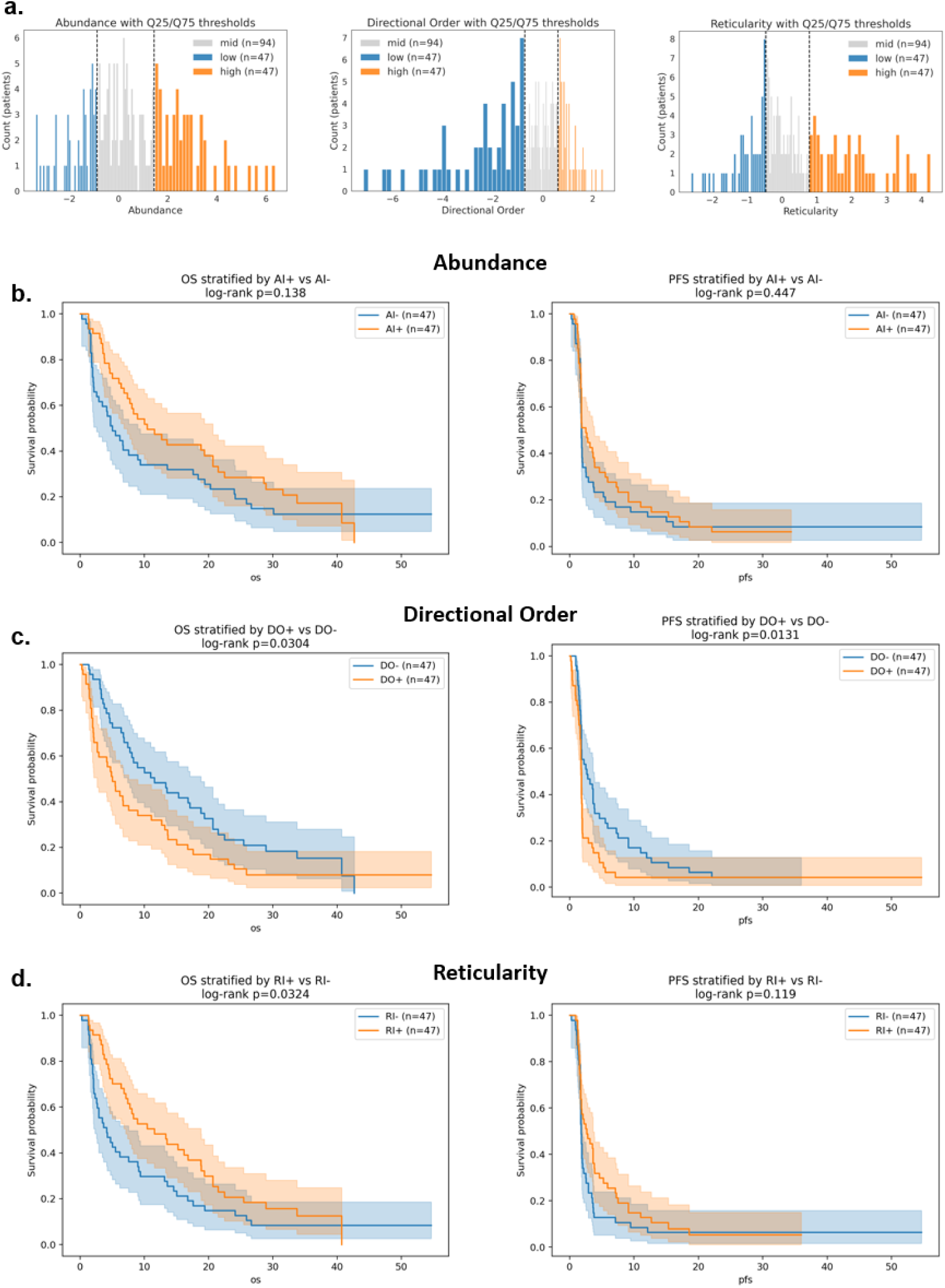
Survival probability of TopNivo patients based on individual collagen indices. a. Distribution of the composite Abundance, Directional Order and Reticularity indices across the 188 patients (47 low, 94 intermediate and 47 high for each index). b–d. Kaplan–Meier curves for overall survival (OS, left) and progression-free survival (PFS, right) according to low (≤Q25) and high (≥Q75) values of the Abundance Index (b), Directional Order Index (c) and Reticularity Index (d). Each comparison includes 47 patients per group; intermediate values were excluded. P-values are from two-sided log-rank tests.

In contrast, patients exhibiting a high Directional Order Index (DOI⁺) displayed shorter survival than patients with low directional order (DOI⁻): OS log-rank p = 0.030, HR = 1.61 (95% CI 1.04–2.48), and PFS log-rank p = 0.013, HR = 1.69 (95% CI 1.10–2.57) (**Figure 6c**). Low Reticularity Index (RI⁻) was likewise associated with shorter OS than high reticularity (RI⁺; log-rank p = 0.032, HR = 1.60, 95% CI 1.04–2.46), whereas the corresponding PFS difference did not reach statistical significance (p = 0.119, HR = 1.39, 95% CI 0.91–2.13; **Figure 6d**). These findings indicate that architectural organization, rather than collagen abundance alone, carries prognostic information.

### Inverse correlation between collagen Directional Order and Reticularity indices

To understand the relationship between collagen architectural classes, we examined the association between directional order and reticularity scores at the patient level. A strong inverse correlation was observed (Spearman ρ = −0.761, p = 9.44 × 10⁻³⁷), indicating that highly aligned collagen matrices tend to exhibit reduced network connectivity, whereas highly connected networks display low directional organization (**Figure 7a**).

**Figure 7.**
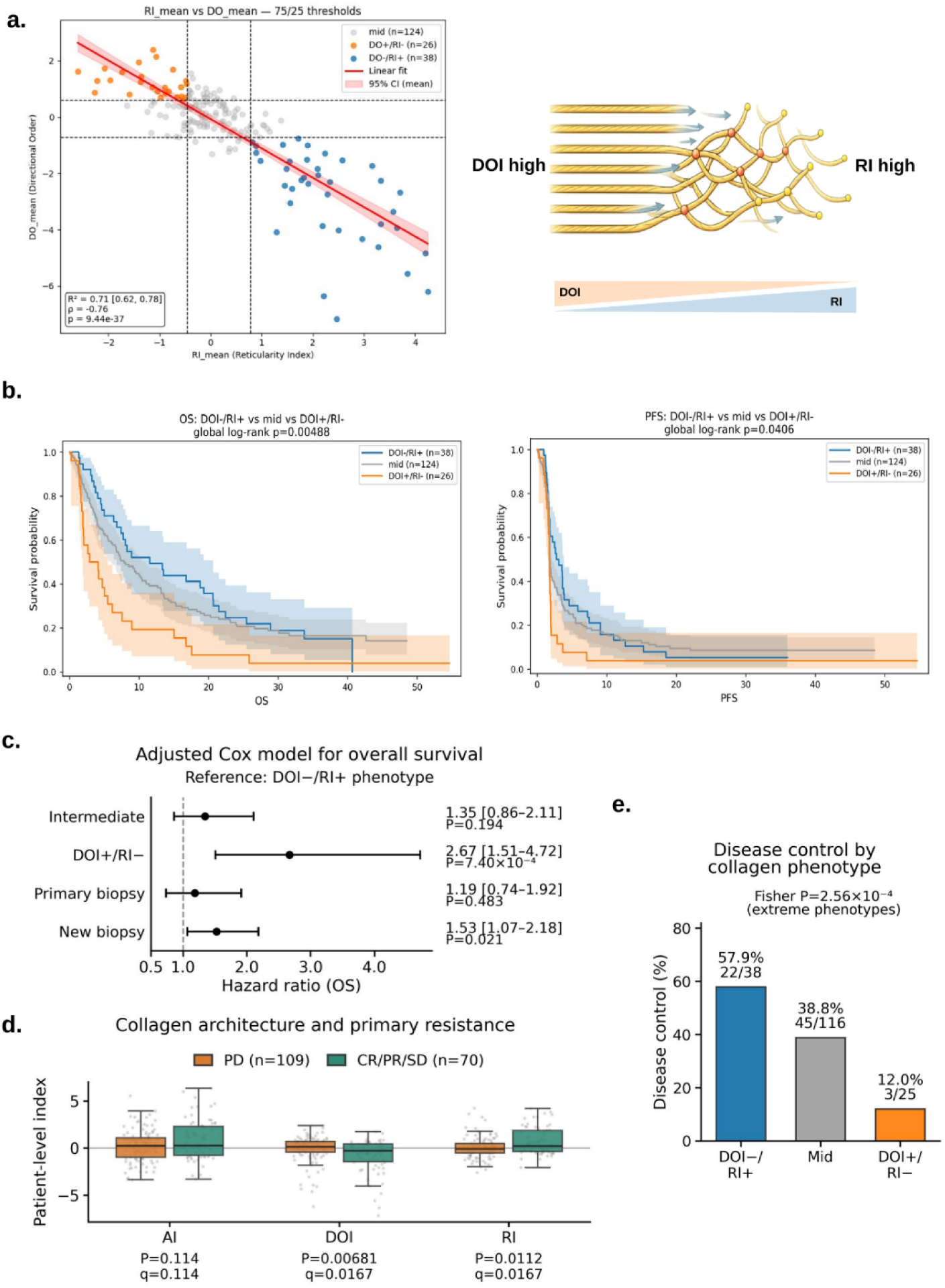
Survival probability and primary resistance according to combined structural collagen descriptors in TopNivo patients. a. Inverse correlation between Collagen Reticularity Index and Directional Order Index (Spearman ρ = −0.761, p = 9.44 × 10⁻³⁷; n = 188). b. Kaplan–Meier analyses of OS (left) and PFS (right) across favorable DOI⁻/RI⁺ (n = 38), intermediate (n = 124), and unfavorable DOI⁺/RI⁻ (n = 26) architectural groups; displayed p-values are global three-group log-rank tests. c. Forest plot from the multivariable Cox proportional hazards model including all 188 patients and adjusting for biopsy site and biopsy type; DOI⁻/RI⁺ is the reference phenotype. Points and bars represent hazard ratios and 95% confidence intervals. d. Patient-level Abundance, Directional Order and Reticularity indices according to primary resistance (PD, n = 109; CR/PR/SD, n = 70). Boxes represent the median and interquartile range; whiskers extend to observations within 1.5 times the interquartile range. Points represent individual patients; two-sided Mann–Whitney p-values and Benjamini–Hochberg-adjusted q-values are displayed. e. Disease-control rate (CR/PR/SD) across the favorable DOI⁻/RI⁺ (n = 38), intermediate (n = 116) and unfavorable DOI⁺/RI⁻ (n = 25) architectural phenotypes among response-evaluable patients; Fisher’s exact p-value compares the two extreme phenotypes.

This structural dependency suggests that directional order and reticularity do not represent independent dimensions but rather define opposing ends of a common architectural continuum. Accordingly, when applying Q25/Q75 thresholding to both scores simultaneously, patients were predominantly distributed along diagonal extremes, with minimal or no occupancy of concordant high/high or low/low quadrants. This observation is consistent with the intrinsic geometric constraints of fibrillar networks, where strong global alignment is typically associated with reduced branching and inter-fiber connectivity.

Patients were stratified according to the structural properties of their collagen architecture using the directional order and reticularity indices. Two extreme architectural phenotypes were defined: (i) collagen networks with low directional order and high reticularity (DO⁻/RI⁺), and (ii) networks with high directional order and low reticularity (DO⁺/RI⁻). Patients not belonging to the extreme quartiles of either index were classified as intermediate (“mid”) profiles.

Kaplan–Meier analyses across the three architectural groups (**Figure 7b**) showed significant global differences for both OS (log-rank p = 4.88 × 10⁻³) and PFS (p = 4.06 × 10⁻²). The 124 patients with intermediate architectural profiles displayed survival curves between the two extreme groups (38 DOI⁻/RI⁺ and 26 DOI⁺/RI⁻), consistent with a graded association. In the direct comparison of the two extreme phenotypes, DOI⁺/RI⁻ was associated with shorter OS (log-rank p = 2.04 × 10⁻³; HR = 2.27, 95% CI 1.33–3.88) and PFS (p = 1.03 × 10⁻²; HR = 1.97, 95% CI 1.16–3.35) relative to DOI⁻/RI⁺.

These findings indicate that collagen remodeling in recurrent and/or metastatic platinum-refractory HNSCC is not characterized by independent increases in directionality or connectivity, but rather by a structural shift between opposing architectural properties. Importantly, this architectural axis demonstrated stronger prognostic stratification than collagen abundance alone, underscoring the relevance of network organization over quantitative load.

A multivariable Cox proportional hazards model including all 188 patients and the three architectural groups was used to evaluate whether this association persisted after adjustment for biopsy site and biopsy type (**Figure 7c**). Using DOI⁻/RI⁺ as the reference, the unfavorable DOI⁺/RI⁻ phenotype was associated with shorter OS (HR = 2.67, 95% CI 1.51–4.72; p = 7.4 × 10⁻⁴), whereas the intermediate group was not significantly different from the reference group (HR = 1.35, 95% CI 0.86–2.11; p = 0.19). The association of the unfavorable phenotype with survival therefore remained after adjustment for the two biopsy-related variables.

### Collagen architecture is associated with primary resistance to immunotherapy

We next distinguished objective response (CR/PR versus SD/PD) from primary resistance (PD versus CR/PR/SD). The composite collagen indices were not significantly associated with objective response (FDR-adjusted q ≥ 0.869 for all three indices). In contrast, primary resistance was associated with higher directional order (Mann–Whitney p = 0.0068, FDR-adjusted q = 0.0167) and lower reticularity (p = 0.0112, q = 0.0167), whereas collagen abundance was not significant (p = 0.114, q = 0.114) (**Figure 7d**). The combined architectural phenotypes showed an even stronger association: disease control (CR/PR/SD) was observed in 22 of 38 patients (57.9%) with DOI⁻/RI⁺ architecture compared with 3 of 25 evaluable patients (12.0%) with DOI⁺/RI⁻ architecture (Fisher’s exact p = 2.56 × 10⁻⁴; **Figure 7e**). Thus, collagen architecture was associated with primary resistance to anti-PD-1 therapy, with high directional order and low reticularity marking the resistant phenotype.

## Discussion

Most biomarker studies on tumor tissue are cell-centered, focusing mainly on cellular or nuclear phenotypes. Here, we investigated the prognostic relevance of a stromal non-cellular phenotype (collagen architecture) and its association with primary resistance to anti-PD-1 therapy. Using HES-stained tumor samples from patients with recurrent/metastatic platinum-refractory HNSCC enrolled in the TopNivo immunotherapy trial, we developed an image analysis pipeline to detect and quantitatively characterize collagen fibers. Graph-based descriptors were used to define three classes of collagen phenotypes capturing collagen load, directional organization and network topology. Survival and treatment-outcome analyses showed that directional order and reticularity, rather than collagen abundance, were the clinically informative dimensions: highly directional, poorly reticulated networks were associated with poorer survival and greater primary resistance, whereas low-directional-order/high-reticularity networks were associated with more favorable outcomes.

Although collagen-specific modalities such as picrosirius red staining and second harmonic generation microscopy provide enhanced fibrillar sensitivity, HES staining was selected for our work due to its routine diagnostic use in the clinical and availability in archival pathology specimens. Digital segmentation and graph-based image analysis allow robust extraction of network topology, aligned organization versus disordered configurations, and abundance metrics from standard brightfield histology, thereby ensuring methodological scalability and clinical translatability. In terms of specificity, HES staining does not discriminate between various types of fibrillar collagens nor does it distinguish between mature and immature fibrils. Picrosirius Red also detects fibrillar collagens ^24^ and under polarized light can distinguish between thick (orange/red) and thin (green) fibers, providing structural information, yet orientation information is affected by section angle. Second Harmonic Generation, which has been used in several pioneering investigations of collagen arrangement in tumor tissue ^14,25^, detects non-centrosymmetric collagen (mainly type I) without staining required. However, it requires multiphoton microscopy, which limits its use for larger studies.

Collagen is known to be upregulated in the tumor stroma, where it is predominantly produced and assembled by CAFs. Counterintuitively, in our study, collagen features related to abundance were not associated with objective response or primary resistance and did not provide prognostic value for survival. This finding may be explained in part by the clinical characteristics of patients enrolled in the TOPNIVO immunotherapy trial. These individuals presented with recurrent and/or metastatic platinum-refractory disease, and the large majority had previously received standard-of-care treatments including platinum-based chemotherapy and radiotherapy. As a result, collagen levels were generally elevated and tumors were frequently embedded within a fibrotic microenvironment and often adjacent to granulation tissue. Importantly, the ROIs selected for analysis were located at or near the tumor stroma interface, in order to capture both tumor cells and their peritumoral stroma. CAFs, and the ECM that they produce, are known to be highly influenced by their proximity to tumor cells. Together, these observations highlight the importance of considering both the clinical profile of patients and selected tumor regions when analyzing and interpreting matrix features of the tumor microenvironment.

Most clinical variables analyzed exhibited weak or limited associations with individual collagen features, whereas significant differences in collagen architecture were observed for tumor- and biopsy-related characteristics. Biopsy site and biopsy type showed broader univariate associations with stromal features than most demographic or baseline clinical variables. In the multivariable Cox model including all 188 patients, the unfavorable DOI⁺/RI⁻ phenotype remained associated with shorter OS after adjustment for biopsy site and biopsy type. This analysis supports an association between collagen architecture and prognosis that is not explained by these two measured biopsy-related variables, although residual confounding and effect modification cannot be excluded.

Oral cavity tumors exhibited higher collagen fiber straightness and lower branching. This site-specific pattern may reflect the distinct anatomical and biomechanical properties of the tongue, a highly organized skeletal muscle subjected to continuous mechanical strain. Such features may arise from the interplay between tumor-driven remodeling and a pre-existing anisotropic stromal environment. Consistent with observations in HNSCC and other solid tumors, aligned collagen fibers have been associated with enhanced directional migration and invasion ^9,14,21^.

Both collagen accumulation and collagen degradation represent functionally active processes. While dense, aligned fibers may impose physical immune exclusion, matrix fragmentation and uptake can biochemically reprogram immune cells, together positioning collagen turnover as a dynamic regulator of tumor immunity.

Although this study provides new insights and analytical tools, it has several limitations that are common to histopathology- and imaging-based analyses. HE staining is highly standardized and supported by large collections of whole-slide images in international public datasets (e.g., TCGA), whereas HES-stained datasets remain more limited and largely restricted to European cohorts. Although variability in staining protocols (e.g., HES saffron concentration) and site-specific differences may introduce bias, similar effects have been reported for HE-stained images in multi-center consortia such as TCGA.

The samples analyzed here do not represent the full diversity of HNSCC. Tumor spatial and temporal heterogeneity also remains an inherent challenge, as summary metrics (e.g., mean or median values) do not fully capture local variations in collagen architecture, and routine sampling may incompletely represent overall tumor heterogeneity. In addition, modeling ECM features as continuous variables and through a unidimensional biomarker provides a tractable but simplified representation of the tumor microenvironment. Future work could extend this framework by integrating additional features, including immune infiltrates, cellular phenotypes, spatial organization, and interaction networks. Finally, as in most histological studies, analyses are performed on two-dimensional sections of inherently three-dimensional collagen structures, which may limit complete structural characterization but represent a widely accepted and practical approach. Future studies incorporating three-dimensional imaging approaches will be essential to achieve a more comprehensive and biologically faithful representation of the tumor microenvironment.

## Methods

### Clinical study, patient characteristics and clinical variables

Tumor samples analyzed in this study were obtained from patients with histologically confirmed recurrent and/or metastatic platinum-refractory HNSCC enrolled in the TopNivo trial (NCT03226756, registration date: 7/19/2017), a French multicentric study of nivolumab with exploratory biomarker objectives. The trial, sponsored by the Unicancer network of French Comprehensive Cancer Centers, was approved by the institutional review board of each participating institution. Written informed consent was obtained from all patients prior to enrollment. Patient characteristics and clinical variables are indicated in Table 1. The quantitative analyses reported here were performed on the 188 TopNivo patients. **Figure 1b** includes an illustrative HNSCC sample from the Check’Up trial (NCT03412058) with a similar patient profile.

### Histological staining and image acquisition

Tumor specimens were obtained from patients prior to onset of treatment with anti-PD1. Unstained sections (4µm) of formalin-fixed, paraffin-embedded (FFPE) tumors were obtained from the Unicancer biobank BB-0033-00050, CRB Centre Léon Bérard (Lyon, France). HES staining was performed using a routine protocol in a Prisma automated slide stainer (SAKURA, Tokyo, Japan) in the Pathology Department of the Antoine Lacassagne Cancer Center in Nice. HES-stained tissue sections were digitalized with a PhenoImager Automated Quantitative Pathology Imaging System (Akoya Biosciences, Inc., Marlborough, MA) using the 40X protocol. Whole slide images (WSI) were viewed using Phenochart version 1.0.8 software for inspection by an expert pathologist and annotation of Regions of Interest (ROI) for quantitative analyses. The selection of ROIs (0.65 mm^2^, mean of 10/tumor) was based on the presence of tumor epithelial cells and stromal tissue, preferentially at the tumor-stroma interface. Glandular structures, muscle, large blood vessels, hemorrhagic and necrotic regions were avoided.

### Imaging Data and Processing

#### Collagen fiber extraction and quantification

##### Saffron stain separation

Saffron stain separation was initially performed on a representative subset of images using a user-guided color deconvolution workflow implemented in Python and integrated into an interactive Napari-based interface (see below). The resulting saffron masks were used to create the training dataset for a convolutional neural network. The trained network was subsequently applied to the remaining samples to automatically segment the saffron-positive collagen signal, thereby avoiding repeated and time-consuming manual adjustment of color-deconvolution parameters.

##### User-guided color deconvolution

RGB histological images were first converted to optical density (OD) space according to the Beer–Lambert law:

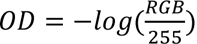, where *RGB* denotes the original image intensities.

To estimate stain-specific color vectors, rectangular regions of interest (ROIs) were manually drawn within representative areas enriched in hematoxylin (H), eosin (E), or saffron (S), while avoiding unstained background regions. For each stain, RGB pixels within the corresponding ROIs were collected and converted to optical density (OD) space. The stain vector was calculated as the normalized mean OD vector of these pixels, yielding one characteristic color direction per stain.

The three stain vectors were assembled into a 3 × 3 stain matrix *M*, whose columns represent the optical density directions of H, E, and S. Assuming a linear mixture model in OD space, the concentration map *C* of each stain was estimated for every pixel by solving:

*OD* = *CM^T^*, using matrix inversion: *C* = *OD*(*M^T^*)^−1^.

To visualize the saffron component independently, a saffron-only RGB image was reconstructed by combining the saffron concentration channel with its corresponding stain vector, while setting the contributions of the other stains to zero. The resulting OD image was converted back to RGB space, producing a saffron-specific image on a white background. A multiplicative gain was then manually adjusted through the interactive interface to refine the visual separation of the saffron signal from residual hematoxylin, eosin, and background staining before export. The gain was selected by visual inspection rather than determined through an automated optimization procedure.

This semi-supervised, ROI-driven strategy enables robust separation of saffron staining while preserving adaptability to inter-slide staining variability.

##### Deep learning–based saffron extraction

The overall saffron-extraction workflow combined manual color deconvolution with supervised deep-learning segmentation. First, saffron masks were generated on a representative subset of HES images using the interactive, user-guided color deconvolution procedure described above. These manually refined masks were then used as pixel-level ground-truth annotations to train a U-Net convolutional neural network. U-Net was selected because its encoder–decoder architecture and skip connections enable accurate pixel-wise segmentation while preserving fine spatial details, making it well suited to histological image segmentation. The trained model takes RGB patches extracted from HES images as input and produces a pixel-wise probability map of the saffron-positive collagen signal. It was subsequently applied to the remaining samples, thereby avoiding repeated manual adjustment of stain-separation parameters for each image.

#### Network architecture

The architecture is based on a customized U-Net architecture (**Figure 2**), namely a symmetric encoder-decoder comprising four resolution levels. The encoder consists of successive convolutional blocks applying two Conv2D(3×3) followed by a batchNorm layer and a ReLU activation layer. The number of channels is doubled at each level, starting with 64 filters at the first level and ending with 512 filters at the last level of the encoder. The spatial resolution is reduced using 2×2 max-pooling.

#### Spatial attention module

The network bottleneck includes an additional convolutional block bringing the number of channels to 1024. At this level, a spatial attention module is applied to weight activations according to their spatial relevance. This module consists of a 1×1 convolution producing a two-dimensional attention map, normalized by a sigmoid function, and used to multiplicatively modulate the bottleneck feature maps. This spatial attention mechanism acts as a learned gating function that suppresses spatially irrelevant activations (e.g. erythrocytes or staining artifacts) while preserving globally coherent collagen structures, particularly at the deepest representation level where semantic context is maximal.

The decoder gradually reconstructs the spatial resolution using 2×2 transposed convolutions, followed by concatenation with the corresponding feature maps from the encoder (skip connections). Each concatenation is followed by a convolutional block identical to those in the encoder. A second spatial attention module is applied after the first decoding block, at an intermediate representation level, in order to reinforce the focus on the relevant regions of the saffron signal while limiting the influence of confusing structures.

The output layer is a 1×1 convolution projecting the final features onto a single channel, followed by a sigmoid activation, producing a continuous probability map of the safran signal. This architecture allows for the integration of both fine local information and global morphological context, which are necessary for collagen separation in a complex histological environment.

#### Loss function and optimization

The model training is based on a composite loss function specifically designed for safran signal segmentation, characterized by a strong imbalance between background pixels and positive pixels. The loss function combines three complementary terms: binary cross-entropy (BCE), Dice loss, and focal loss.

BCE loss is used to ensure stable calibration of output probabilities at the pixel-by-pixel level. In order to limit its influence in a context of marked class imbalance, this term is weakly weighted in the total loss. Let *p_i_* ∈ [0,1] be the predicted probability for pixel *i*, et *y_i_* ∈ {0,1} the value of the reference mask. Binary Cross-Entropy (BCE) is defined as:

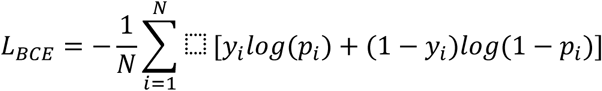

Dice loss is calculated based on predicted probabilities and reference masks, and aims to maximize the overall overlap between the prediction and the actual data. This term promotes consistent segmentation across regions and limits the impact of class imbalance.

Dice loss is defined as:

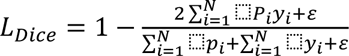 where *ε* is a numerical stabilization term.

A focal loss term is added to emphasize learning on difficult pixels, corresponding to false positives and false negatives. This term is based on adaptive weighting of errors *ω_i_*, increasing the contribution of pixels for which the prediction is incorrect or uncertain, particularly at the edges of the saffron signal and in regions with chromatic ambiguities, where *ω_i_* = [(1 − *p_i_*)*y_i_* + *p_i_*(1 − *y_i_*)]².

Focal loss is then defined as: 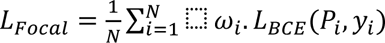

Total loss is defined as a weighted combination of these three terms, with Dice loss and focal loss contributing equally to optimization, while BCE plays a secondary regularization role. This formulation improves the robustness of segmentation in the face of annotation noise and intensity variations related to coloring conditions.

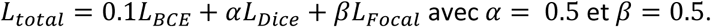

Optimization is performed using the Adam algorithm with a fixed learning rate of 1×10⁻⁴. The model is trained on overlapping image patches, and performance is evaluated on an independent validation set using validation loss and the Dice coefficient.

##### Image preprocessing

Grayscale collagen images were first normalized to the [0,1] range to standardize intensity scaling across samples. A Gaussian smoothing (*σ* = 1 *px*) was applied to attenuate high-frequency noise while preserving the overall morphology of the fibrillar structures.

Prior to Frangi filtering, each saffron prediction map was normalized to the [0, 1] range. When the image exhibited dark fibrillar structures on a predominantly bright background, identified by a median intensity greater than 0.6, the entire image was inverted using I’=1−I. This global inversion ensured that collagen fibers appeared bright for Frangi vesselness filtering. A multiscale Frangi filter (σ=1,2, and 3 pixels) was applied to enhance elongated fibrillar structures. For each image, the normalized Frangi response was binarized at its 80th percentile, thereby retaining pixels with the strongest vesselness responses. This percentile was selected empirically by visual inspection of representative images and was kept fixed throughout the analysis. Following morphological cleaning and skeletonization, individual fiber segments were reconstructed from the skeleton, and segments shorter than 5 µm were excluded from fiber-level analyses.

A binarization and morphological cleaning step was applied prior to skeletonization to ensure reliable fiber extraction. To this end, the Frangi-enhanced image was first thresholded to obtain a binary mask, which was refined using a morphological opening operation to remove small bright artifacts and thin spurious connections between fibers. Finally, connected components smaller than a user-defined minimum fiber length were removed. This procedure ensures that only relevant collagen fibers are retained for downstream skeletonization and quantitative analysis.

##### Skeletonization and pruning

A medial-axis skeleton was computed from the cleaned binary collagen mask. To remove spurious terminal branches generated by local segmentation irregularities, a simple spur-pruning procedure was applied: skeleton endpoints (pixels with a single skeletal neighbor) were iteratively removed for *N* iterations (with *N* defined by the user for all images). This results in a cleaner representation of the fiber backbone prior to graph extraction and fiber tracing.

##### Graph-based fiber extraction

Following collagen segmentation and skeletonization, the medial-axis representation was transformed into a topology-preserving graph to enable the extraction of individual collagen fibers. Each pixel of the binary skeleton was modeled as a node in an undirected graph G, with edges established between 8-connected neighboring pixels. This construction retains the full connectivity of the collagen network, including linear segments, bifurcations, and terminal points.

For every node in the graph, the degree, corresponding to the number of skeletal neighbors, was computed to identify key topological landmarks. Nodes were classified as endpoints (degree = 1), interior linear nodes (degree = 2), or branchpoints (degree ≥ 3). Endpoints and branchpoints were designated as interest points that delineate the boundaries of individual fibers.

Extraction of each fiber was performed by identifying all non-branching paths connecting pairs of interest points. Starting from each endpoint or branchpoint, the algorithm followed one outgoing edge at a time and advanced sequentially from pixel to pixel, always selecting the forward neighbor distinct from the previously visited node. The walk terminated upon reaching another endpoint or branchpoint, resulting in the isolation of a single collagen segment. Edges used during completed paths were marked as visited to prevent redundant exploration, ensuring that each physical fiber was extracted exactly once.

Each collagen segment was represented as an ordered sequence of pixel coordinates defining a continuous polyline along the collagen backbone. This topology-aware representation was used to compute the fiber- and image-level descriptors defined in the following sections.

### Multiscale descriptors

#### Per-fiber quantitative descriptors

For each extracted fiber, geometric and intensity-based descriptors were computed, including arclength, chord length, straightness, orientation (via PCA), curvature, width (from distance transform sampling), and mean intensity sampled along the medial axis.

##### 1. Fiber length

The discrete length of each fiber was first characterized by the number of skeletal pixels, defined as *N* =∣ {*p_i_*}*_i_*_=1_ ∣, where {*p_i_*} denotes the ordered set of medial-axis coordinates describing the fiber backbone. This provides a discrete proxy for fiber extent.

To obtain the true geometric length of each fiber, the medial-axis polyline was treated as a sequence of points (*p*_1_, *p*_2_, ⋯, *p_n_*) tracing the trajectory of the collagen backbone. The Euclidean distance between each pair of consecutive points was computed, and the total arclength in pixel units was obtained by summing these distances:

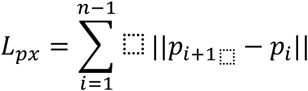

This value was then converted to physical units by multiplying by the pixel size *s* en (µ*m*/*px*), yielding the fiber length *L_k_* in micrometers.

This provides an accurate estimate of the physical arclength of each collagen fiber, as it accounts for local curvature and directional changes along the backbone rather than relying on endpoint-to-endpoint distance or raw pixel counts. The resulting metric captures the geometric complexity of the fiber while remaining robust to discretization effects inherent to skeleton-based representations.

##### 2. Fiber chord length

The chord length of each collagen fiber was defined as the straight-line Euclidean distance between its two terminal points. Given the ordered skeletal coordinates (*p*_1_, ⋯, *p_n_*) describing a fiber, the chord length corresponds to the distance between the first and last points of the sequence. Formally, if *a* = *p*_1_ and *b* = *p_n_*, the chord length is computed as |*b* − *a*|_2_ and subsequently scaled by the physical pixel size to express the result in micrometers.

This measure provides an estimate of the fiber’s end-to-end extent, independent of any intermediate curvature. In combination with the arc length, the chord length enables the computation of straightness and provides complementary information on the global geometry of collagen fibers.

##### 3. Fiber straightness

Straightness was defined as the ratio between a fiber’s chord length and its arc length. For a given collagen segment, the chord length represents the straight-line Euclidean distance between the two terminal points, whereas the arc length corresponds to the cumulative distance along the medial-axis polyline. Straightness *S* was therefore computed as:

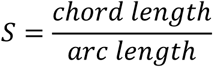

with values constrained to the interval (0,1]. A value of 1 indicates a perfectly straight fiber, while lower values reflect increasing curvature or tortuosity. This normalized formulation provides a scale-independent descriptor of global fiber geometry and complements curvature-based metrics by capturing the overall deviation of a fiber from a straight trajectory.

##### 4. Fiber orientation

The global orientation of each collagen fiber was estimated by applying a principal component analysis (PCA) to the coordinates of its corresponding skeleton. For each fiber, the set of skeletal points was first centered by subtracting their mean coordinate values, thereby removing any dependence on the fiber’s absolute position within the image. PCA was then applied to this point cloud, and the first principal component (the direction explaining the greatest spatial variance) was used as an estimate of the fiber’s principal axis.

The direction vector derived from this principal component was then converted into an angle using the arctangent, providing the orientation of the segment relative to the horizontal axis of the image. To account for the bidirectional nature of collagen fibers, whose orientation is equivalent under angles of 180° and −180°, the resulting angle was mapped onto the interval [−90°, 90°). This normalization ensures that fibers oriented in opposite directions but sharing the same geometric axis are assigned the same orientation value.

This procedure yields a robust, direction-invariant (but axis-sensitive) estimator of fiber orientation, enabling consistent characterization of the fibrillar architecture across all analyzed images.

##### 5. Fiber curvature

Local fiber curvature was estimated from the ordered medial-axis polyline. For each fiber represented by the sequence of two-dimensional coordinates r i =(x i, y i), the x i and y i coordinate sequences were independently smoothed along the ordered point index using a one-dimensional Gaussian filter (σ=1 point). This procedure reduces pixel-scale directional fluctuations introduced by skeletonization while preserving the overall fiber trajectory. Smoothing was applied only to fibers containing at least seven points. Unit tangent vectors were subsequently estimated from finite differences between consecutive smoothed coordinates, and local curvature was approximated as the magnitude of the change in tangent direction divided by the corresponding local arclength increment.

For each consecutive pair of coordinates *p_i_* and *p*_{*i*+1}_, the unit tangent vector *t_i_* was estimated from the normalized displacement between the two points. The change in direction along the fiber was then quantified by the difference *Δt_i_* = *t*_{*i*+1}_ − *t_i_*, while the corresponding arclength increment *ΔS_i_* was computed in micrometers based on the image resolution.

The local curvature *κ_i_* was defined as:

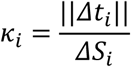

which provides a discrete and numerically stable approximation of the continuous curvature of the fiber backbone. For each fiber, we reported two summary statistics: (i) the mean absolute curvature, reflecting the overall deviation of the fiber from a straight trajectory, and (ii) the maximum curvature, capturing localized regions of pronounced bending. Both metrics are expressed in 1/*μm*.

This formulation provides a descriptor of fiber tortuosity that is invariant to translation and insensitive to local segmentation noise, thus enabling reliable quantification of stromal architectural differences across samples.

##### 6. Fiber width

The local width of each collagen fiber was estimated from the Euclidean distance transform (DT) computed on the binary collagen mask. Because the DT encodes, for every skeletal pixel, the distance to the nearest background boundary, sampling the DT along the fiber backbone provides a direct approximation of the fiber radius. The local width at each point *p* = (*x*, *y*) was therefore defined as 2 × *DT*(*p*), converted to micrometers using the physical pixel size.

For each fiber, the DT was sampled at all coordinates of the medial-axis polyline, and the resulting set of local width estimates was summarized by its mean, median, and standard deviation. This approach provides a robust, topology-consistent quantification of fiber thickness without requiring explicit segmentation of individual fiber boundaries.

##### 7. Fiber intensity

For each collagen fiber, mean intensity was calculated as the arithmetic mean of the normalized image values at the pixels belonging to the fiber’s medial-axis skeleton. This centerline-based descriptor summarizes the collagen-associated signal along the fiber backbone without integrating intensity over the full fiber width. Values are reported in normalized arbitrary units.

#### Image level collagen metrics

Per-image metrics were obtained by aggregating fiber-level descriptors and by direct analysis of the binary collagen mask. These included total collagen area, collagen density, total fiber length, fiber count, branching density, alignment score based on structure tensor anisotropy, orientation disorder, lacunarity, fractal dimension, and average and total collagen intensity.

##### 1. Collagen area

The total collagen area *A_c_* was computed directly from the binary collagen mask (). In this mask, collagen-positive pixels are encoded as 1 and all other pixels as 0. Therefore, summing the mask yields the exact number of collagen-positive pixels. This value was then converted into a physical surface measurement by multiplying it by the squared pixel size (µm²/px²), providing the collagen area expressed in micrometers squared.

##### 2. Collagen density

Collagen density was defined as the proportion of the ROI area occupied by collagen *A_c_*. It was computed by dividing the collagen-positive area by the total ROI area, and the resulting ratio was multiplied by 100 to express it as a percentage.

##### 3. Collagen total fiber length

The total collagen length *L_total_* within the ROI was defined as the sum of the arclengths of all individual fiber segments *L_k_* extracted from the skeleton () :

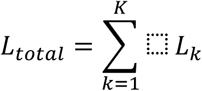

##### 4. Length density

Length density is defined as the total length *L_total_* of collagen calculated in µm, normalized by the area of tissue present in the ROI *A_ROI_* converted to µm², thus determining a length density expressed in µm per µm². This normalization allows comparison between tissue samples with different areas.

##### 5. Collagen fiber number

The total number of collagen fibers per ROI is calculated by counting each individual fiber extracted from the collagen skeleton (section skeletonization and pruning).

##### 6. Length, straightness, width and curvature

Once the individual fibers had been extracted and quantified, certain measurements were aggregated to obtain statistics per ROI, describing the overall organization of collagen. This was the case for fiber length, straightness, and width. For these three measurements, the mean and median were calculated by aggregating all individual measurements per ROI.

Unlike length and straightness, curvature is an intrinsically local quantity and very sensitive to noise. Curvature was therefore summarized at the ROI level by its mean value only, as this more accurately captures the contributions of regions with high curvature and the overall geometric complexity of the collagen network.

##### 7. Branches and Endpoints

At the ROI level, endpoints were defined as skeleton pixels with exactly one neighboring skeleton pixel in an 8-connected neighborhood, whereas branch points were defined as skeleton pixels with three or more neighboring skeleton pixels. *N*_endpoints_ and *N*_branches_were calculated as the total numbers of endpoint and branch-point pixels, respectively, within the ROI.

Furthermore, in order to take into account variations in collagen content from one image to another, these numbers were normalized relative to the total length of the skeleton Ltotal expressed in micrometers, which made it possible to obtain the densities of the endpoints and branching points:

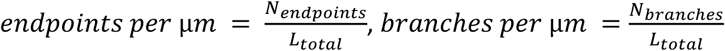

Once normalized, these topological descriptors provide a scale-independent characterization of the fragmentation and connectivity of the collagen network. Higher values indicate greater branching and structural complexity.

##### 8. Collagen Alignment score

The degree of collagen fiber alignment was quantified from the binary collagen mask using the two-dimensional structure tensor, also referred to as the second-moment matrix (Bigün and Granlund, 1987). Horizontal and vertical image gradients, *I_x_* and *I_y_*, were computed using Sobel operators. The tensor components were obtained by Gaussian smoothing of the gradient products 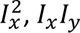, and 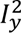. For each pixel, eigenvalues *λ*1 and *λ*2 of the resulting structure tensor were derived. Local anisotropy was then quantified using a normalized consistency measure defined as follows: 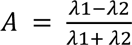 ou *λ*1 ≥ *λ*2.

This measure varies between 0, corresponding to locally isotropic structures, and 1, corresponding to highly anisotropic and directionally aligned structures.

The collagen alignment score at the ROI level was obtained by calculating the average of the local anisotropy values across all collagen pixels. In addition, the standard deviation of the anisotropy values was calculated in order to capture the spatial heterogeneity of fiber alignment across the ROI.

##### 9. Quantification of collagen orientation disorder

The spatial gradients *I_x_* and *I_y_* on the horizontal and vertical axes, respectively, are calculated on the ROI. These gradients are mainly non-zero at the fiber contours, where the intensity changes from 0 to 1. From these gradients, the local orientation *Θ* with

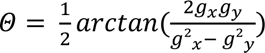 is derived. The result is a local orientation map, expressed in radians, defined for each collagen pixel in the ROI. The values are then converted to degrees to obtain an angular value describing the local orientation of collagen across the entire ROI.

The global orientation disorder was finally quantified as the standard deviation of these local orientation angles across the image. Low values indicate a highly aligned collagen architecture with a dominant orientation, whereas high values reflect increased angular dispersion and a more disorganized, multidirectional collagen network.

##### 10. Gaps, lacunarity and fractal dimension of the collagen network

To quantify higher-order architectural properties of the collagen network, we derived gaps area, lacunarity and fractal dimension from the binary collagen mask (bin_mask). Internal gaps were defined as enclosed voids within the collagen compartment. Briefly, the collagen mask was morphologically hole-filled, producing a filled mask in which all interior cavities surrounded by collagen were set to positive. The gaps mask was then obtained as the set difference between the filled and original masks (*gaps* = *filled* ∖ *bin_mask_*). The total area of gaps was computed as the number of pixels in the gap areas multiplied by the squared pixel size, yielding an area expressed in *μm*².

Spatial heterogeneity of collagen occupancy was quantified using a multi-scale lacunarity measure. For each window size *s* ∈ {8,16,32} pixels, the binary mask was convolved with an *s* × *s* uniform kernel to obtain local collagen occupancy counts, sampled on a regular grid with stride *s*. Lacunarity at scale *s* was defined as the ratio *Var*(*Xs*)/*Mean*(*Xs*)², where *Xs* denotes the sampled occupancy counts. The final lacunarity score was obtained by averaging this quantity across scales, with empty masks returning 0.

Fractal complexity of the collagen mask was estimated using a robust box-counting procedure across scales *s* ∈ {2,4,8,16,32,64} pixels. For each scale, the mask was zero-padded to ensure that image dimensions were multiples of *s*, then partitioned into non-overlapping *s* × *s* tiles. The number of occupied tiles *N*(*s*) (i.e., tiles containing at least one collagen-positive pixel) was computed. The fractal dimension *D* was estimated as the slope of a linear fit of log *N*(*s*) *versus* − *log* (*s*).

##### 11. Collagen intensity

In order to quantify collagen signal intensity at the image level, two complementary intensity descriptors were calculated from the ROI.

The average collagen intensity was defined as the average intensity of the pixels in the collagen-positive region. This measurement reflects the average strength of the collagen signal in the tissue and is independent of the spatial extent of the collagen network.

In addition, the total collagen intensity was calculated as the sum of all pixel intensities in the collagen mask. This quantity incorporates both the intensity and spatial extent of the collagen signal, providing an overall measure of collagen content.

### Statistical analysis

For analyses of associations between individual collagen features and clinical variables, measurements obtained from multiple regions of interest were aggregated at the patient level using the median. Associations with continuous or ordinal clinical variables were assessed using Spearman’s rank correlation. Binary clinical variables were analyzed using two-sided Mann–Whitney U tests, with rank-biserial correlation used as the corresponding effect-size measure. Categorical variables with more than two levels were analyzed using Kruskal–Wallis tests, with η² used to quantify effect size. Multiple testing was controlled using the Benjamini–Hochberg false discovery rate procedure. For outcome analyses in the clinical cohort, features were grouped into abundance, directional-order and reticularity families. Features with opposite biological directionality were sign-oriented so that higher values corresponded to greater abundance, greater directional order or greater reticularity. Within each family, values were winsorized at the 1st and 99th percentiles; non-negative features with skewness ≥ 1.5 were log1p-transformed; missing values were median-imputed; and features were standardized. The first principal component within each family was then used as the ROI-level composite index. ROI-level composite scores were averaged within each patient. Treatment outcome was examined using two complementary endpoints: objective response (CR/PR versus SD/PD) and primary resistance (PD versus CR/PR/SD). Differences in composite indices between outcome groups were assessed using two-sided Mann–Whitney U tests with Benjamini–Hochberg correction across the three indices; Fisher’s exact test was used to compare disease-control rates between architectural phenotypes. For survival analyses of individual collagen indices, patients in the lower and upper quartiles of the patient-level score distribution (≤Q25 and ≥Q75, respectively) were classified as low and high groups, while intermediate cases were excluded. OS and PFS were depicted using Kaplan–Meier curves and compared using log-rank tests; Cox proportional hazards models were used to estimate hazard ratios and 95% confidence intervals. In the combined directional-order/reticularity analysis, all 188 patients were classified as low-directional-order/high-reticularity, high-directional-order/low-reticularity, or intermediate. A multivariable Cox proportional hazards model including all three architectural groups was used to evaluate the association between collagen architecture and OS after adjustment for biopsy site and biopsy type, with the low-directional-order/high-reticularity group as reference.

## Data availability

The data generated in this study consist of histological images and associated quantitative analyses of tissue sections obtained from patients enrolled in the TopNivo (NCT03226756) clinical trial. The original histological images are not publicly available owing to restrictions governing the use and sharing of patient-derived material and associated data. Access to these images may be granted upon reasonable request to the corresponding author, subject to approval by the clinical trial sponsor and compliance with applicable ethical and data protection requirements. Access to the patient-level quantitative image descriptors and associated clinical data required to verify the reported analyses is likewise subject to approval by the clinical trial sponsor and applicable ethical and data protection requirements.

## Code availability

The custom code developed for the geometric analysis of collagen architecture and the associated computational analyses is currently maintained in a private GitHub repository. The code underlying the reported analyses will be made available to editors and reviewers upon request during peer review and a code-only version is planned upon acceptance of the manuscript, subject to applicable data protection and sharing requirements.

## Acknowledgements

This work has been supported by the French government, through the UCAJ.E.D.I. Investments in the Future project (ANR-15-IDEX-01) and the France 2030 plan managed by the National Research Agency (ANR-23-IACL-0001). Support was also obtained from the Fondation ARC (ARCTHEM2021020003210), and the CNRS MITI interdisciplinary program. The authors kindly acknowledge Samah Rekima (iBV Experimental Histopathology facility), Belinda Desrues, Morgane Rogissart, Amel Ait Mouffok and Guil Sinvani for help with slide management, digitalization and ROI annotation. Nicolas Gadot (Anatomopathologie Recherche de Lyon-Est), Nicolas Toussan (Centre Antoine Lacassagne, Nice) and Damien Ambrosetti (Centre Hospitalier Universitaire de Nice) are gratefully acknowledged for slide processing and assistance with HES and HE stainings.

## Author contributions

E.V.O.-S. conceptualized the study. E.B. developed the image analysis pipeline and performed quantitative and statistical analyses. X.D., L.B.-F. provided guidance on the study design and computational analyses. F.J. was involved in image analyses. A.S. performed histological staining and pathological evaluation. C.E. and C.L.T. conducted the clinical trials *TopNivo* and *Check’Up*, respectively. I.B. coordinated project funding. M.J., C.L., and L.M. oversaw project management and logistics. S.T.-E. coordinated the biobank and tissue sectioning. B.C. and T.F. curated the clinical data. E.V.O.-S. and E.B. drafted the manuscript, X.D. and L.B.-F and A.-O.H. and F.A. critically revised the manuscript, and all authors reviewed and approved the final version of the manuscript.

